# Disrupting 9-oxylipin biosynthesis influences local and systemic gene networks to negotiate reduced susceptibility to insects and pathogens of cotton (*Gossypium hirsutum*)

**DOI:** 10.64898/2026.12.02.770801

**Authors:** Róisín C. McGarry, Kilian Dehlouz, Suman Pandey, Serdar Bozdag, Jyoti Shah, Brian G. Ayre

**Author notes:** **Corresponding author**: Róisín C. McGarry.

## Abstract

Cotton is the world’s most important fiber crop, but yield and harvest quality are undermined by invading pests. Plant-synthesized oxylipins, specifically 9-hydroxy fatty acids resulting from 9-lipoxygenase (9-LOX) activity, can stimulate the activity of diverse insects and pathogens. We previously demonstrated that modest reductions in the expression of the cotton 9-LOX-encoding genes *GhLOX1* and *GhLOX5* significantly reduced cotton aphid fecundity and delayed the onset and progression of *Fusarium* wilt disease caused by *Fusarium oxysporum* f. sp. *vasinfectum* race 4 (FOV4). Because these phenotypes arose from small changes in target gene expression, we hypothesized that *GhLOX1* and *GhLOX5* influenced broader defense-associated gene networks. To identify pathways associated with 9-LOX-mediated susceptibility, we integrated comparative co-expression network analyses, local and systemic transcriptomic responses, and virus-induced gene silencing. Our analyses identified *GhLOX1* and *GhLOX5* as highly connected members of aphid– and FOV4-responsive gene modules. Perturbing *GhLOX1* and *GhLOX5* levels revealed coordinated changes in genes involved in cell wall reinforcement, phloem transport, and the activation and regulation of hormone signaling pathways. Together, these results suggest that 9-LOX-mediated oxylipin signaling plays an important role in coordinating susceptibility responses to insect and fungal threats and highlight *GhLOX1* and *GhLOX5* as promising targets for broad-spectrum resistance in cotton.

**Highlight:** Perturbing the 9-LOX-encoding genes in cotton rewires local and systemic gene networks to negotiate reduced susceptibility to diverse agronomic threats.

**Funding information:** This research was supported by USDA-NIFA award 2021-67028-34114 (RCM, JS, and BGA) and Cotton Inc. award No. 22-327 (RCM and BGA).

## INTRODUCTION

Cotton (*Gossypium* spp.) is a globally important crop and cornerstone of agricultural and textile economies around the world. Following an interspecific hybridization of two diploid progenitors and subsequent polyploidization ∼1-2 million years ago (Paterson et al., 2012), two tetraploid lineages, *Gossypium hirsutum* (Upland cotton) and *Gossypium barbadense* (Pima cotton), rose to prominence. Today, these two species anchor a multi-billion-dollar industry (Chen et al., 2007), with Upland and Pima cotton contributing ∼95% and ∼5% of worldwide production, respectively. Cultivated primarily for its seed fiber, cotton is highly valued for diverse products, including textiles, industrial cellulose, medical supplies, and more. However, crop yields and fiber quality remain under constant threat from invading pests and pathogens, and new strategies are urgently needed to mitigate these biotic stresses.

Managing insect pests is a prominent cultivation cost, and expenses fluctuate with growing conditions and pest pressure. Among the most common and damaging pests are cotton aphids (*Aphis gossypii* Glover), which use their stylets to penetrate the sieve elements of the phloem and feed on sugars and nutrients in the sap. Strong cotton aphid infestations can occur at any point in the field season and stunt plant growth and reduce yields; late-season infestations can leave sticky honeydew on open bolls, which compromises fiber quality. Added to this, cotton aphids transmit over 50 different viruses, which can further undermine crop vigor.

Root vascular pathogens, like *Fusarium oxysporum* f. sp. *vasinfectum* (FOV), which causes *Fusarium* wilt disease, are particularly challenging to control. This fungal pathogen persists as spores in soils and fallow fields over multiple growing seasons. In response to cotton root exudates, the FOV spores germinate and colonize the root surface. The hyphae then penetrate roots and extend through the conducting tissues of the xylem, blocking vascular transport and killing plants (Zhou et al., 2026). There are six races of FOV, with the highly virulent FOV race 4 (FOV4) spreading internationally. While Pima-S6 presents some natural resistance to FOV4 and is incorporated into cotton breeding programs (Ulloa et al., 2022; Ulloa et al., 2016; Ulloa et al., 2023), the genetic basis for this cultivar-specific resistance is not understood (Ojeda-Rivera et al., 2024). No cotton variety is resistant to all races of FOV.

Bolstering cotton resilience against cotton aphids and FOV4 requires identifying the early signaling pathways regulating plant host defenses. Lipids and lipid-derived signals, such as oxylipins, are active in navigating these responses. Plant-synthesized oxylipins are bioactive metabolites resulting from the oxygenation of polyunsaturated fatty acids, primarily linoleic acid (C18:2) and linolenic acid (C18:3) (Feussner & Wasternack, 2002). The addition of oxygen to the C9 or C13 position is catalyzed by 9-lipoxygenases (9-LOX) or 13-lipoxygenases (13-LOX), respectively, along with α-dioxygenases. The resulting 9*S* or 13*S* hydroperoxides are further metabolized through at least seven distinct downstream branches to yield a diverse array of metabolites. Among these, several 13-LOX-derived compounds, such as jasmonic acid, 12-oxo-phytodienoic acid (OPDA), allene oxides, and green leaf volatiles, are well-characterized regulators of plant growth and defense (Archer et al., 2023; Browse, 2009; Hazman et al., 2015; Huang et al., 2017; Kazan, 2015; Liu & Park, 2021; Pieterse et al., 2012; Santino et al., 2013; Wasternack & Hause, 2013; Wasternack & Strnad, 2016; Yan & Xie, 2015).

The 9-hydroxy fatty acids resulting from 9-lipoxygenase activity (9-LOX) are increasingly recognized as susceptibility factors that promote the growth and development of many microbes and pests. Mutations in the maize (*Zea mays*) susceptibility factor *ZmLOX3* reduce infections by multiple fungal pathogens, including *Fusarium verticilliodes*, *Colletotrichum graminicola*, *Cochliobolus heterostrophus,* and *Ustilago maydis* (Gao et al., 2007; Pathi et al., 2020). The Arabidopsis 9-LOX-encoding genes *AtLOX1* and *AtLOX5* facilitate *Fusarium graminearum* infections and colonization by green peach aphids. The Arabidopsis *lox1 lox5* double mutants exhibit reduced susceptibility to *F. graminearum*, with less fungal DNA accumulating in leaves compared to controls (Nalam et al., 2015). Loss-of-function *Atlox5* mutants impair aphid feeding from sieve elements, resulting in fewer insects supported by the mutant plants. Reciprocal grafting experiments show that AtLOX5 activity in the roots supports aphid infestations in the shoot, and 9-hydroxy fatty acids are consumed by the aphid, suggesting that the 9-oxylipins are long-distance signals conveying susceptibility (Nalam et al., 2013; Nalam et al., 2012).

We previously investigated whether the cotton 9-LOX-encoding genes influenced cotton aphid infestations and FOV infections. The cotton orthologs of the Arabidopsis 9-LOX-encoding genes were identified as *GhLOX1*, *GhLOX5-2*, and *GhLOX5-9* (McGarry et al., 2024). Expression analyses demonstrated that these genes were differentially expressed in the roots, leaves, and apices of cotton plants, and their expression was induced in response to cotton aphids and FOV. Simultaneously targeting *GhLOX1* and the *GhLOX5* paralogs for virus-induced gene silencing (VIGS) with Tobacco rattle virus (TRV) modestly reduced target gene expression in the tissues analyzed. However, when the VIGS-(TRV:GhLOX1,5) treated plants were challenged with FOV, the onset and progression of *Fusarium* wilt were delayed and disease severity attenuated compared to TRV-treated and uninoculated control plants. Similarly, cotton aphid fecundity was reduced in the TRV:GhLOX1,5-treated cotton compared to controls. These findings suggested that modest reductions in the abundance of the *GhLOX1* and *GhLOX5* gene products influenced larger genetic networks to negotiate reduced susceptibility to FOV and cotton aphids.

We hypothesized that uncovering these larger networks in Upland cotton would identify comprehensive responses to biotic stresses. We predicted that dissecting local and systemic responses to cotton aphids and FOV would help resolve the roles of the 9-LOX gene products, and lipid signaling more broadly, in mediating cotton susceptibility. Here, using comparative co-expression network analyses, we identify distinct clusters of cotton genes that correlate with early responses to cotton aphid infestations in leaves and FOV infections in roots. These analyses distinguish *GhLOX1* and *GhLOX5* as molecular signatures of these traits. We used VIGS to perturb *GhLOX1* and *GhLOX5* levels and then challenged VIGS-treated cotton plants with cotton aphids or FOV. By analyzing the transcriptomes from local and systemic cotton tissues, we distinguish roles for the 9-LOX gene products in immediate defense responses and early long-distance signaling in cotton. Together, our findings demonstrate that the 9-LOX-encoded gene products act dynamically throughout plants to re-wire genetic programs in response to different biotic stressors.

## MATERIALS AND METHODS

### Plants and growth conditions

Delinted cotton (*Gossypium hirsutum*) Coker 312 seeds were germinated in 3.5-inch pots using a coarse-cut potting mix (2 parts Sta-green Fruit, Flower, and Vegetable Potting Soil Mix: 1 part Sta-green Tree and Shrub Garden Soil: and 1 part perlite) in a growth chamber at 25 °C with 16 h day / 8 h night photoperiod.

### Virus-induced gene silencing

The identification of gene-specific target sequences for virus-induced gene silencing (VIGS) was previously reported (McGarry et al., 2024). Based on functional characterizations, the TRV virus harboring *GhLOX1*, *GhLOX5-2*, and *GhLOX5-9* VIGS target sequences arranged in tandem was used. Briefly, 300 bps from the coding sequences of *GhLOX1*, corresponding to 733-1032 bp of Gohir.A13G108000 and Gohir.D13G111000, *GhLOX5-*2, corresponding to 332-630 bp of Gohir.A02G031300 and Gohir.D02G038000, and *GhLOX5-9*, corresponding to 697-997 bp of Gohir.A09G215000 and Gohir.D09G217500, were cloned in tandem in TRV RNA 2 vector pYL156 (Liu Y. et al., 2002; Liu Y. L. et al., 2002) to construct pYL156:GhLOX1,5 (McGarry et al., 2024) (**Fig. S1**). Recombinant viruses were introduced to *Agrobacterium tumefaciens* GV3101 MP90 by electroporation. Virus inoculations proceeded by *Agro*-infiltration, as previously described (McGarry & Ayre, 2024). Immediately prior to infiltration, the TRV RNA 2 strains pYL156 and pYL156:GhLOX1,5 were mixed in equal volume with TRV RNA 1 to produce TRV and TRV:GhLOX1,5, respectively. At 4 days post-germination (dpg), the cotyledons were infiltrated with *A. tumefaciens* cultures harboring recombinant viruses. Inoculated plants were covered with a dome and maintained out of direct light at room temperature for ∼ 12 hours before returning to the growth chamber set to 25 ℃ and 16 h light / 8 h dark photoperiod.

### FOV challenges

*Fusarium oxysporum* f. sp. *vasinfectum* race 4 was cultured on 0.5 X potato dextrose agar at 28 ℃ for seven days. The solid agar supporting the hyphae was used to inoculate 250 mL liquid cultures of 0.5 X potato dextrose, and this was incubated at 28 ℃ with shaking at 250 rpm for seven days to induce spores. FOV spores were harvested by filtering the cultures through MiraCloth (EMD Millipore Corp., Billerica, MA, USA). The filtrate was centrifuged at 4000 *g* in a swinging bucket centrifuge (Sorvall Legend XTR, Thermo Fisher Scientific, Waltham, MA, USA) for 15 min at room temperature. The pellets were resuspended with 40 mL of sterile water. The spore density was calculated using a hemocytometer. The volume of the spore resuspension was adjusted to achieve a concentration of 1 x 10^7^ spores mL^-1^.

Uninoculated, TRV-, and TRV:GhLOX1,5-treated plants at 21 days post-inoculation (dpi) were treated with the FOV spores by root plunges as described (**Fig. S1**) (McGarry et al., 2024; Wang et al., 2020). Briefly, six replicate plants from each virus treatment were removed from 3.5-inch pots, and the roots were gently bathed in water to remove larger pieces of potting mix. The roots were plunged into the FOV spore culture for 3 min and the plants were immediately re-potted. A fresh volume of spore culture was used for each virus treatment. As controls, the roots from six replicate plants of each virus treatment were similarly treated and plunged into water for 3 min before repotting. Plants were returned to the growth chamber at 25 ℃ and 16 h light / 8 h dark photoperiods.

### Aphid challenges

The cotton aphid colony was maintained on young Coker 312 seedlings grown at 30 ℃ with 16 h day / 8 h dark photoperiod. At 21 dpi, uninoculated, TRV-, and TRV:GhLOX1,5-treated plants were challenged with aphids. Cages were constructed as previously described (McGarry et al., 2024). A cage was adhered to the largest expanded leaf of 12 replicate plants per virus treatment. Approximately 10 adult aphids were deposited in the cages of six replicate plants of each virus treatment, with the remaining six replicate plants from each virus treatment supporting empty cages (**Fig. S1**). Plants were returned to a growth chamber at 25 ℃ and 16 h day / 8 h dark photoperiod.

### RNA isolation and RNA-Seq library preparation

After 72 h of the FOV challenge, all plants were harvested. Plants were removed from the pots. The roots were gently washed in water to remove the larger pieces of potting mix and briefly blotted to dry. The roots and the unexpanded sink leaves, which did not show signs of wilt at 72 h post-FOV challenge, from six replicate plants from each virus and FOV treatment were harvested separately to liquid nitrogen.

After 72 h of the cotton aphid challenge, all plants were harvested. The expanded leaf tissues surrounding but not including the tissues to which the cage was adhered and unexpanded sink leaves from six replicate plants from each virus treatment receiving aphids or the control challenge were harvested separately to liquid nitrogen.

RNA was isolated from the harvested tissues of three replicate plants from each virus x stressor treatment combination. Frozen tissues were homogenized using a GenoGrinder 2010 (Spex Sample Prep, Metuchen, NJ, USA) with 8 mm metal ball bearings. Approximately 100 mg of frozen and homogenized tissue was used for RNA extraction by CTAB (Gambino et al., 2008). Genomic DNA was removed by Turbo DNaseI digestion (Thermo Fisher Scientific). RNA quality was assessed by gel electrophoresis and quantified by nanodrop. Approximately 300 ng of RNA was used for NEBNext Ultra II Directional RNA Library Prep Kit for Illumina with NEBNext Poly(A) mRNA Magnetic Isolation Module (New England Biolabs, Ipswich, MA, USA), as per the manufacturer’s instructions. Library yield and quality were determined at the UNT Genomics Core using the Agilent High Sensitivity D1000 ScreenTape® assay (Agilent Technologies, Santa Clara, CA, USA). Twelve libraries, each at 2 nM, were sequenced per flow cell with high output for 75 cycles on a NextSeq 500 at the UNT Genomics Core.

### Processing sequencing reads

On average, over 40 million single-end reads were obtained from each library. Reads from the four lanes on the NextSeq 500 flowcell were concatenated. Read quality was determined using FASTQC in KBase (Arkin et al., 2018), with median quality scores ≥ 32 over the 75 bp reads. Reads were processed in KBase using the following pipeline: reads were aligned to the *Gossypium hirsutum* transcriptome v3.1, DOE-JGI, http://phytozome.jgi.doe.gov, using HISAT2 v2.1.0 (Kim et al., 2019), and transcripts were assembled using StringTie v2.1.5 (Kovaka et al., 2019). In the R Studio environment (R Development Core Team, 2013), the raw gene counts were filtered: genes with missing data or zero read counts across all samples were removed; lowly expressed genes, with the sum of counts across the dataset < 10, were also removed. The filtered raw count matrix was normalized using the Median-of-Ratios and Variance Stabilizing Transformation (VST) methods in DESeq2 v1.20.0 (Love et al., 2014). Expression data were reported as standard depth-normalized counts. Differential gene expression between paired treatments was determined using DESeq2 v1.20.0. Significantly differentially expressed genes (DEGs), with adjusted *p*-value ≤ 0.05 and |log_2_ ratio| ≥ 1, were analyzed further. DEGs from pair-wise comparisons were visualized by Venn diagrams. Comparative gene ontology (GO) enrichment was determined using *readr* (Wickham et al., 2026b), *dplyr* (Wickham et al., 2026a), *clusterProfiler* (Yu et al., 2012), and *ggplot2* (Wickham, 2016) libraries in R Studio with the *G. hirsutum* v3.1 reference annotation, and minimum *p* value, adjusted for false discovery rate, at ≤ 0.05. GO enrichment results were visualized using dotplots. QuickGO was used to browse GO terms (Binns et al., 2009).

### Weighted gene co-expression network analyses (WGCNA)

WGCNAs were conducted using expression data from previously described experiments (McGarry et al., 2024). Briefly, 18 libraries were constructed from the leaves of TRV, TRV:GhLOX1,5, and uninoculated cotton plants challenged with aphids or a control for 72 h. Another 18 libraries were generated from the roots of TRV, TRV:GhLOX1,5, and uninoculated cotton plants challenged with FOV or a control treatment for 72 h. Library sequencing and processing were completed as described (McGarry et al., 2024). The variance-stabilized normalized counts of the top 20,000 DEGs, generated from DESeq2, were analyzed using the WGCNA package in R (Langfelder & Horvath, 2008). A soft-thresholding power of 12 was used to satisfy scale-free topology, with a minModuleSize = 100 and mergeCutHeight = 0.25. GO enrichment was performed on each module using the R package *clusterProfiler*. The functional themes most strongly enriched within each module were used to annotate the module-trait heatmaps. Hub genes within each of the 18 modules were identified based on strict Module Membership thresholds of |Hub_Score_MM| ≥ 0.95 and ranked by their Intramodular Connectivity (kWithin). AI was used to modify R scripts.

### Statistical analyses

IBM SPSS Statistics v. 31.01.0. was used for statistical analyses. Differences in target gene expression among virus treatments were determined using the General Linear Model with multivariate ANOVA followed by *post-hoc* tests by Tukey’s HSD (*p* < 0.05). The effects of the stressor (FOV or aphids) on target gene expression were determined using *t*-tests with unequal variance between TRV and uninoculated or TRV and TRV:GhLOX1,5-treated plants.

## RESULTS

### Comparative co-expression analyses identify unique and overlapping networks responding early to cotton aphids and FOV

We hypothesized that identifying the genetic signatures associated with early aphid infestations and FOV infections would uncover unique and shared responses by cotton to these biotic stresses. To test this, we used weighted gene co-expression network analysis (WGCNA). This “guilt-by-association” strategy was predicted to identify clusters of genes with similar spatial and temporal expression profiles, suggesting similar functions in response to aphid infestations and FOV infections.

RNA-Seq libraries generated from experiments testing aphids and FOV4 interactions in cotton leaves and roots, respectively (McGarry et al., 2024), were used in WGCNA. Dendrograms of highly interconnected genes from the top 20,000 significantly <u>d</u>ifferentially <u>e</u>xpressed <u>g</u>enes (DEGs) were generated and clustered into 18 modules. The correlations between cotton aphids (**Fig. 1A**) or FOV (**Fig. 1B**) with these 18 modules were depicted in heatmaps, with positive correlations shown in red and negative correlations shown in blue. The primary functional theme of each module was determined using gene ontology (GO) enrichment analysis of all genes within the module (**Fig. 1**).

**Figure 1:**
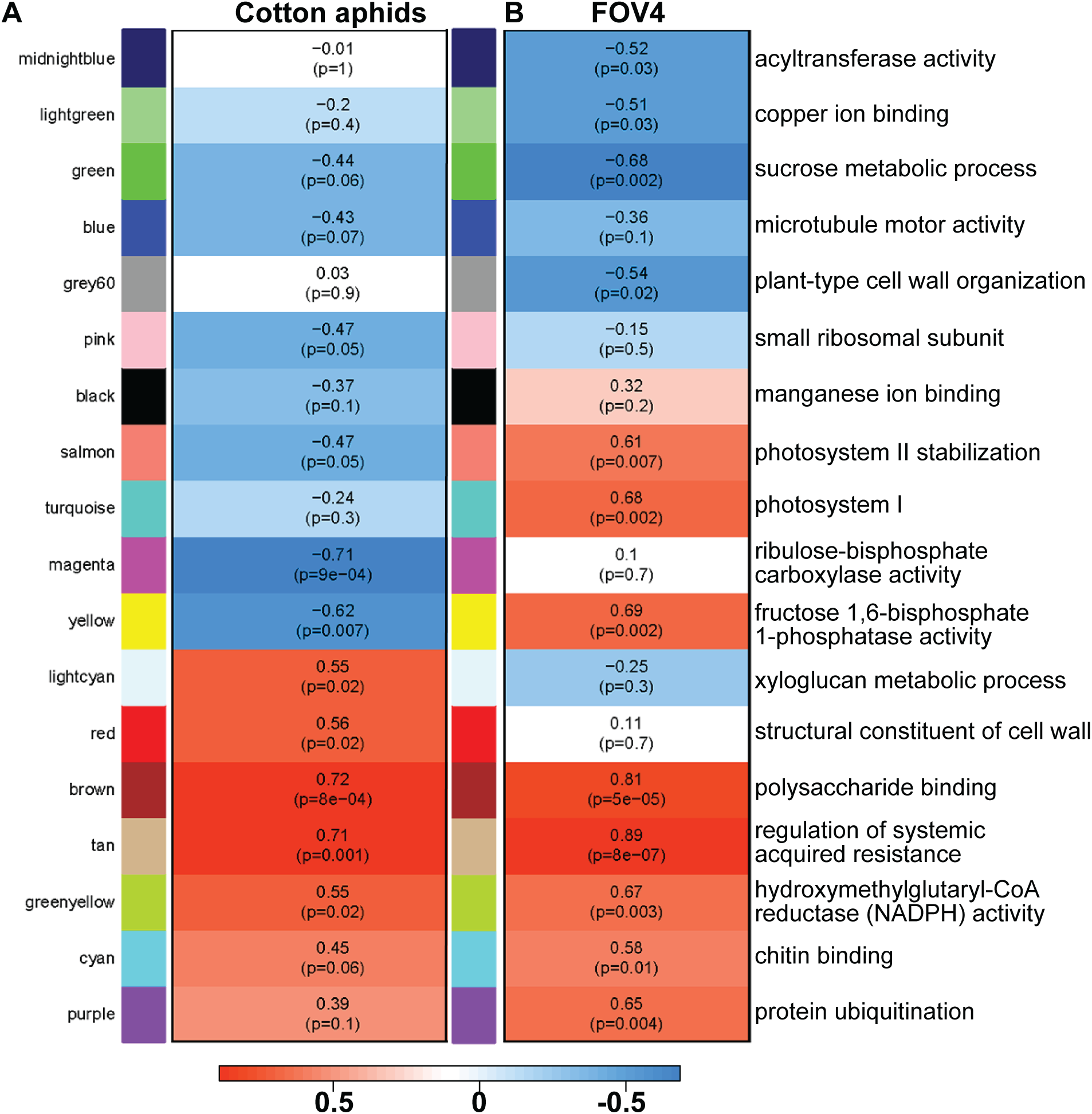
Cotton aphids and FOV4 were co-expressed with distinct clusters of genes. The module-trait maps show the correlation of **A)** cotton aphids and **B)** FOV4 in heat maps with 18 different modules. Stronger correlations are colored in red, and *p*-values are shown in parentheses. The heat maps are annotated with the primary functional theme of each module determined by GO enrichment analysis.

Both biotic stressors significantly and positively correlated with brown (*p* ≤ 8 x10^-4^), tan (*p* ≤ 0.001), and greenyellow (*p* ≤ 0.02) modules, and negatively correlated with the green (*p* ≤ 0.06) module (**Fig. 1**). The hub genes within each of these were identified based on their strong module memberships (> 0.95), meaning the expression profiles of the hub genes tightly mirrored the overall module eigengene. GO term enrichment analysis was performed on the hub genes to better understand their biological activities (**Table S1**). The 1389 genes of the brown module were characterized by an overall theme related to polysaccharide binding, with the 59 hub genes related to protein kinase activity. Notably, wall-associated kinases are shown to modulate chitin signaling to provide resistance to fungal diseases such as FOV (Wang et al., 2020). The tan module included 448 genes related to the regulation of systemic acquired resistance, with 12 hub genes characterized by DNA-binding transcription factor activity. A predicted NIM1/NPR1-interacting protein associated with salicylic acid-dependent systemic acquired resistance and WRKY transcription factors showed the greatest network connectivity, meaning that these genes co-expressed most strongly and robustly with all other genes within the tan module (**Table S1**). NPR1 is the master regulator of salicylic acid-mediated systemic acquired resistance, and WRKY transcription factors can activate *NPR1* expression to amplify the systemic acquired resistance signal (Yu et al., 2001). NPR1-dependent signaling is demonstrated in defense responses mounted by Arabidopsis and wheat (*Triticum aestivum*) against *Fusarium graminearum* (Makandar et al., 2010; Makandar et al., 2012). The greenyellow module included 468 genes with a primary functional theme related to hydroxymethylglutaryl-CoA reductase (NADPH) activity. This module was driven by just four hub genes involved in signal transduction. The green module, which correlated negatively with cotton aphids and FOV4, was characterized by sucrose metabolic processes. Among the 1215 genes in this module were 73 hub genes related to nucleic acid binding and DNA transcription factors. Two modules in the heatmaps, yellow and salmon, showed opposite interactions: both negatively correlated with cotton aphids (yellow: *p* = 0.007; salmon: *p* = 0.05) but positively with FOV (yellow: *p* = 0.002; salmon: *p* = 0.007). Among the 1387 genes in the yellow module, 105 genes fit the criteria as hub genes and these were represented by GO terms related to cellular metabolism, including glycolysis, protein folding, and carbohydrate metabolism. Among the 338 genes of the salmon module, 27 were hub genes, and these were enriched in GO terms relating to membranes. Taken together, these network analyses suggested that cotton aphid infestations and FOV4 infections correlated significantly with multiple clusters of co-expressed genes involved in the transduction of signals, including systemic acquired resistance. Modules related to cellular metabolism and membrane function showed divergent transcriptomic responses to cotton aphids and FOV, which could reflect opposing regulatory patterns by the biotic stressors or general differences between roots and leaves.

We questioned whether the 9-LOX-encoding genes were included among co-expression networks correlated with cotton aphids and FOV. The *GhLOX1* homoeologs (Gohir.A13G108000 and Gohir.D13G111000) were assigned to the turquoise module, which correlated significantly with FOV (*p* ≤ 0.002). Gohir.A13G108000 and Gohir.D13G111000 had module memberships of 0.54 and 0.81, respectively, suggesting that the *GhLOX1* genes were significant but likely not the drivers of gene expression in this network. The *GhLOX5-2* homoeologs (Gohir.A02G031300 and Gohir.D02G038000) were assigned to the green and pink modules, respectively, with strong negative module memberships (–0.73 and –0.87) while the *GhLOX5-9* homoeologs (Gohir.A09G215000 and Gohir.D09G217500) were assigned to the green and salmon modules, respectively, with similarly strong negative memberships (–0.81 and –0.80). Thus, *GhLOX5-2* and *GhLOX5-9* were strongly associated with these modules but exhibited expression patterns inverse to the respective modules. Taken together, the 9-LOX-encoding genes were assigned to modules that correlated with cotton aphid infestations and FOV infections. Based on their module memberships, and consistent with our hypothesis, the 9-LOX-encoding genes likely represent functional effectors acting downstream of the module hubs rather than primary network drivers.

### GhLOX1 and GhLOX5 reprogram local and systemic genetic networks in response to cotton aphid infestations

Earlier work demonstrated that modest changes to *GhLOX1* and *GhLOX5* levels significantly reduced cotton aphid fecundity (McGarry et al., 2024). To better understand how the 9-LOX-encoding genes mediated local and systemic responses to aphid infestations, we perturbed *GhLOX1* and *GhLOX5* expression with VIGS and challenged plants with cotton aphids. As previously described, a 900-bp silencing sequence that simultaneously targeted *GhLOX1*, *GhLOX5-2*, and *GhLOX5-9* was cloned to produce TRV:GhLOX1,5 (McGarry et al., 2024). Cotton seedlings were inoculated with TRV:GhLOX1,5 or TRV, and uninoculated cotton plants were included as controls. At 21 days post-inoculation (dpi), insect cages were adhered to an expanded leaf on all plants. Approximately 10 apterous aphids were deposited in the cages of plant receiving the aphid challenge; empty cages served as controls for all virus treatments. (**Fig. S1**). After 72 h of the challenge, the leaves bearing the insect cages as well as the systemic, insect-free leaves from each plant were harvested separately to liquid nitrogen. RNA was isolated and used to construct RNA-Seq libraries for Illumina sequencing.

We first examined how target gene expression was impacted in different cotton tissues following VIGS and the cotton aphid challenge. As shown in **Fig. 2**, the *GhLOX1*, *GhLOX5-2*, and *GhLOX5-9* homoeologs, represented as “A” and “D”, were expressed in the caged and systemic leaves, with *GhLOX5-2_A* generally being more abundant in systemic leaves than in caged leaves. Silencing the target genes with TRV:GhLOX1,5 significantly reduced *GhLOX5-2A* accumulation compared to the TRV and uninoculated controls in the caged leaves, but the VIGS treatment otherwise only modestly affected transcript levels. Challenging the TRV:GhLOX1,5-treated plants with aphids significantly reduced *GhLOX1_A* and *GhLOX1_D* levels in systemic leaves compared to the TRV-treated plants infested with aphids (**Fig. 2**). These findings were similar to previous reports (McGarry et al., 2024).

**Figure 2:**
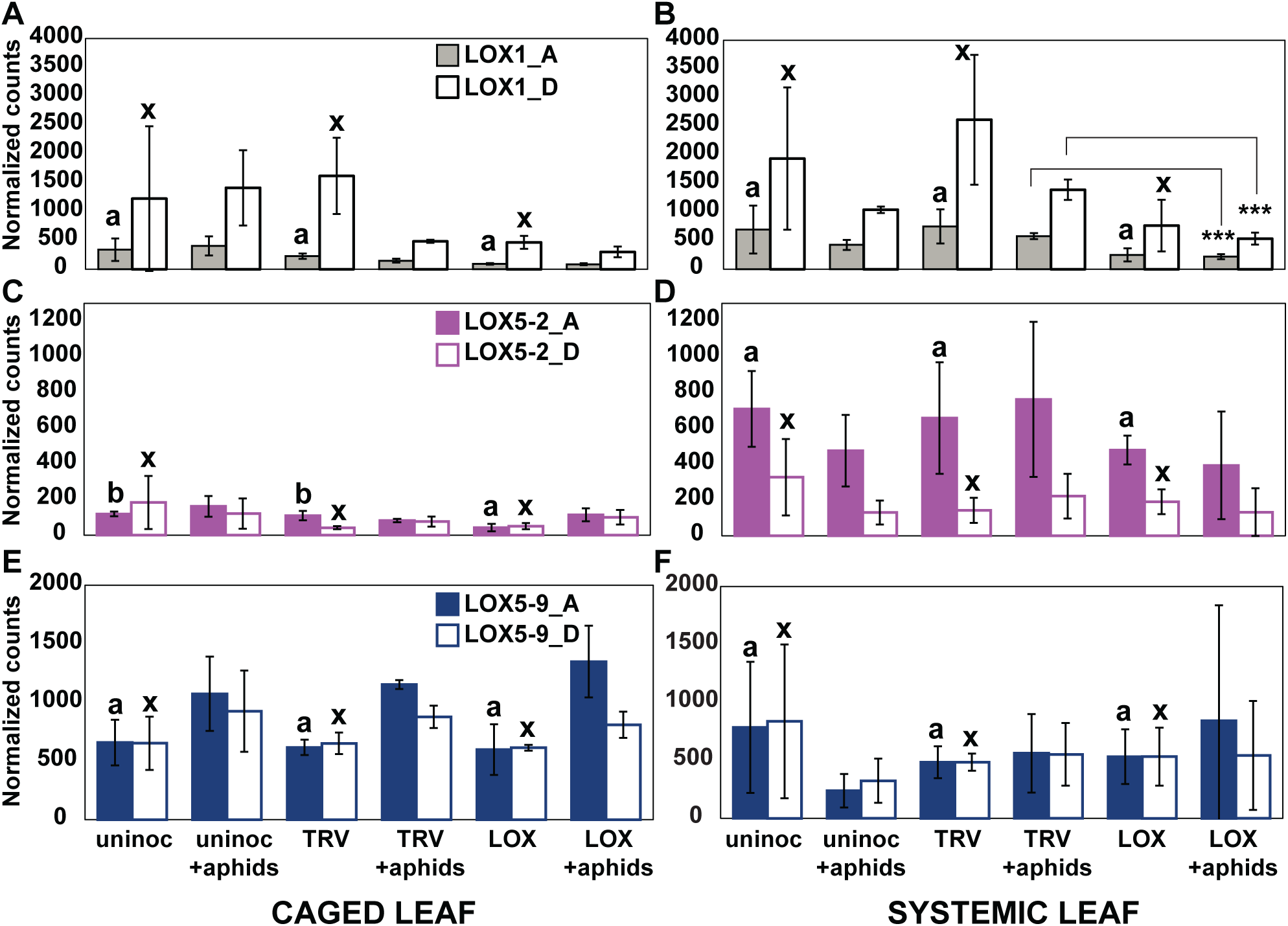
*GhLOX1* and *GhLOX5* were differentially expressed in caged and systemic leaves following virus-induced gene silencing and cotton aphid challenges. Uninoculated, TRV-, and TRV:GhLOX1,5-treated plants were challenged with cotton aphids or a control (*n* = 3 plants per virus and challenge). The *GhLOX1* (A, B), *GhLOX5-2* (C, D), and *GhLOX5-9* (E, F) homoeologous genes (indicated by “_A” or “_D”) were quantified in the leaves bearing the aphid cages (A, C, E) and in young systemic leaves (B, D, F). Expression was determined by RNA-Seq and is represented as normalized counts. Error bars are means ± SD. The effects of the viruses were determined among the no-aphid treatments using ANOVA with post-hoc test by Tukey’s HSD, with significant differences (*p* < 0.05) represented by lower-case letters. The effect of aphids on target gene expression was determined by *t*-tests, with *** indicating significant differences at *p* < 0.01.

We hypothesized that the TRV:GhLOX1,5 treatment affected early signaling networks to reduce the susceptibility response when plants were exposed to aphids. To test this, we examined the local and systemic transcriptomes from uninoculated, TRV-, and TRV:GhLOX1,5-treated cotton following an aphid challenge or mock treatment. Significantly differentially expressed genes (DEGs) were identified in pair-wise comparisons for all treatments. As shown in **Fig. 3A** and **B**, the aphid challenges significantly affected global gene expression across virus treatments. The combined stresses of TRV and cotton aphids impacted the largest numbers of DEGs, which was consistent with earlier findings suggesting synergy with multiple stressors (McGarry et al., 2024). Gene ontology (GO) enrichment analysis of up-regulated DEGs unique to the TRV-treated plants exposed to cotton aphids identified genes related to DNA transcription factors and cell walls. The down-regulated DEGs were characterized by GO terms suggesting suppression of growth and defense (**Fig. S3, Table S2**)

**Figure 3:**
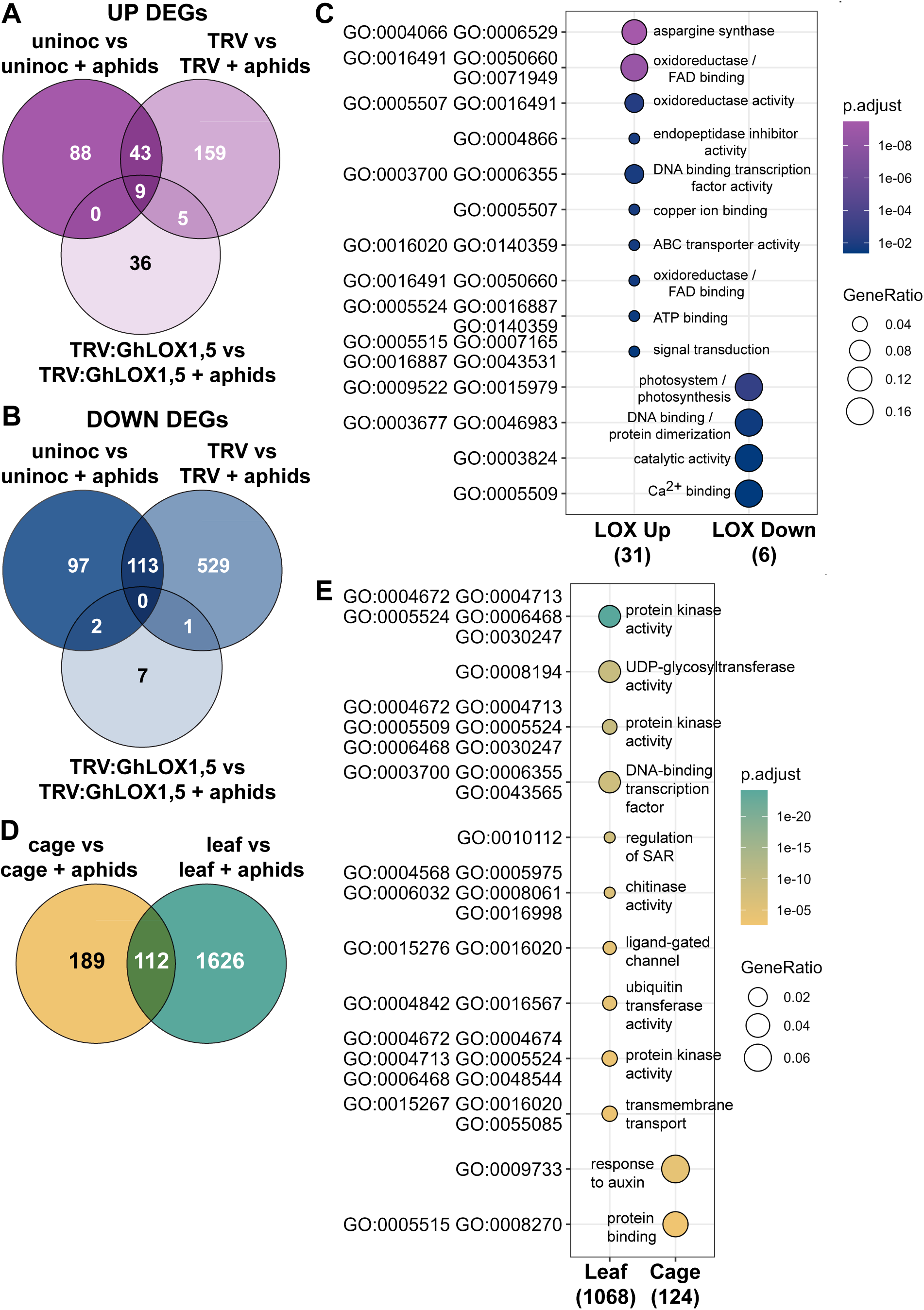
Aphid infestations affected cotton transcriptomes. **A)** Venn diagram representing significantly differentially expressed genes (DEGs) up– and **B)** down-regulated in pair-wise comparisons between uninoculated, TRV-, and TRV:GhLOX1,5-treated plants challenged with aphids or a control treatment. DEGs had adjusted *p*-values ≤ 0.05 and |log2| fold change ≥ 1. **C)** Gene ontology (GO) term enrichment of the up– and down-regulated DEGs unique to the TRV:GhLOX1,5 + aphid treatments. Enrichment is depicted in a dotplot, with GO terms and corresponding annotations shown. The sizes of the dots represent the gene ratio, meaning the proportion of DEGs included in a specific GO term, and the color coding represents the adjusted *p*-values. **D)** The Venn diagram illustrates the DEGs between the caged and systemic leaves in response to cotton aphids. **E)** GO enrichment of genes specific to the caged and systemic leaves. GO terms and corresponding annotations are shown. The sizes of the dots represent the gene ratio and the color coding indicates the adjusted *p*-values.

The TRV:GhLOX1,5-treated plants exhibited unique responses to the aphid stress, with 36 DEGs up-regulated and 7 DEGs down-regulated. We conducted GO enrichment analysis, which distinguished genes related to asparagine synthase, oxidoreductase activity, and DNA binding as enriched among the up-regulated genes, while genes related to photosynthesis were among those down-regulated (**Fig. 3C**). Asparagine is one of the predominant amino acids involved in the transport of nitrogen through the phloem and is characteristic of herbivory-induced changes in plant metabolism (Zhou et al., 2015). The significant enrichment of multiple genes related to oxidoreductase activity is consistent with the oxidative bursts associated with plant responses to biotic and abiotic stresses. Green peach aphid infestations of Arabidopsis induce both rapid oxidative bursts as well as more sustained oxidative responses (Xu et al., 2021). Oxidative bursts are also associated with reinforcing cell wall cross linkages in response to biotic stressors (Lamb & Dixon, 1997). The down-regulation of photosynthesis-related genes is a classic response to biotic attack, enabling resources to be diverted for immediate defense responses (Berger et al., 2004; Bilgin et al., 2010; Ehness et al., 1997; Swarbrick et al., 2006; Truman et al., 2006). Collectively, this genetic profile suggests that the 9-LOX-encoding genes influence nutrient remobilization in cotton in response to aphid stress.

We questioned how the early local and systemic cotton genetic networks, across all virus treatments, respond following the aphid infestation. We compared the DEGs responding to the aphid infestations in the leaves bearing the cages to the systemic and aphid-free leaves (**Fig. 3D**). Surprisingly, the aphid treatments impacted nearly ten times more DEGs in the systemic leaves compared to the caged leaves bearing the aphids. GO term enrichment analysis demonstrated that the DEGs in the systemic leaves were enriched in genes related to protein kinase activity, UDP-glycosyltransferase activity, DNA binding transcription factor activity, and transmembrane transport; a smaller number of genes were significantly enriched in systemic acquired resistance (SAR) and chitinase activity (**Fig. 3E, Table S3**). UDP glycosyltransferases transfer sugar molecules from activated donors to acceptor molecules. This regulation broadly controls active and inactive pools of plant hormones and promotes plant immunity by increasing reactive oxygen species and callose deposition (Zhao et al., 2025). Collectively, these enriched GO terms suggest the long-distance transduction of the aphid signal within 72 h. The DEGS from the caged leaves bearing aphids showed enrichment in protein binding and response to auxin (**Fig. 3E**). In addition to auxin impacting plant growth responses, aphids are known to manipulate auxin levels to promote feeding and suppress immune response activation (Grover et al., 2024; Han et al., 2025). Taken together, these findings demonstrate that the caged and systemic tissues respond differently to aphids, with local responses reflecting aphid-induced alterations to support infestations and systemic responses demonstrating the synthesis of defense compounds and the activation of long-distance signaling networks.

We investigated whether the genetic networks unique to *GhLOX1* and *GhLOX5* responded differently in local and systemic tissues. We identified four DEGs from the TRV:GhLOX1,5-genetic network that demonstrated significant differences in abundance in the caged vs systemic leaves (**Fig. 4**). The genes expressed within the caged leaves compared to the systemic leaves included a predicted sieve element occlusion protein (Gohir.D03G168100), a non-specific lipid transfer protein (Gohir.D01G136000), and a late embryogenesis abundant hydroxyproline-rich glycoprotein (Gohir.A01G139250; **Fig. 4A, C-E**). Sieve element occlusion proteins are thought to seal damaged sieve tubes to restrict aphid access to the nutrient-rich photoassimilate stream (Ernst et al., 2012) but, in doing so, may create smaller sinks for sap-feeding insects (Knoblauch et al., 2014). By binding diverse lipids, the non-specific lipid transfer proteins have key roles in protecting plants from biotic stressors (Liu et al., 2015). These small proteins, with a conserved eight-cysteine motif, transport lipid-derived molecules to modify the cuticle, cell walls, and membranes (Liu et al., 2015; McLaughlin & Tumer, 2025). *DEFECTIVE in INDUCED RESISTANCE 1* (*DIR1*) encodes a non-specific lipid transfer protein. Arabidopsis *dir1* mutants have normal local resistance to pathogens but do not produce the mobile signal needed for systemic acquired resistance in distal tissues. DIR1, bound to lipids and other lipid transfer proteins, moves through the phloem vasculature to prime systemic defense responses (Maldonado et al., 2002). Late-embryogenesis abundant hydroxyproline-rich glycoproteins reinforce cell walls during pathogen attack (Deepak et al., 2010). These findings suggest that *GhLOX1* and *GhLOX5* act through genetic networks to influence cell wall reinforcement and phloem transport near the sites of aphid infestations. One gene, Gohir.D11G312500, demonstrated a slight yet significant increase in abundance in the systemic leaves compared to caged leaves (**Fig. 4A, B**). This gene product encodes a predicted Toll-interleukin nucleotide binding leucine rich repeat receptor, a hallmark of effector-triggered immunity (Cui et al., 2015).

**Figure 4:**
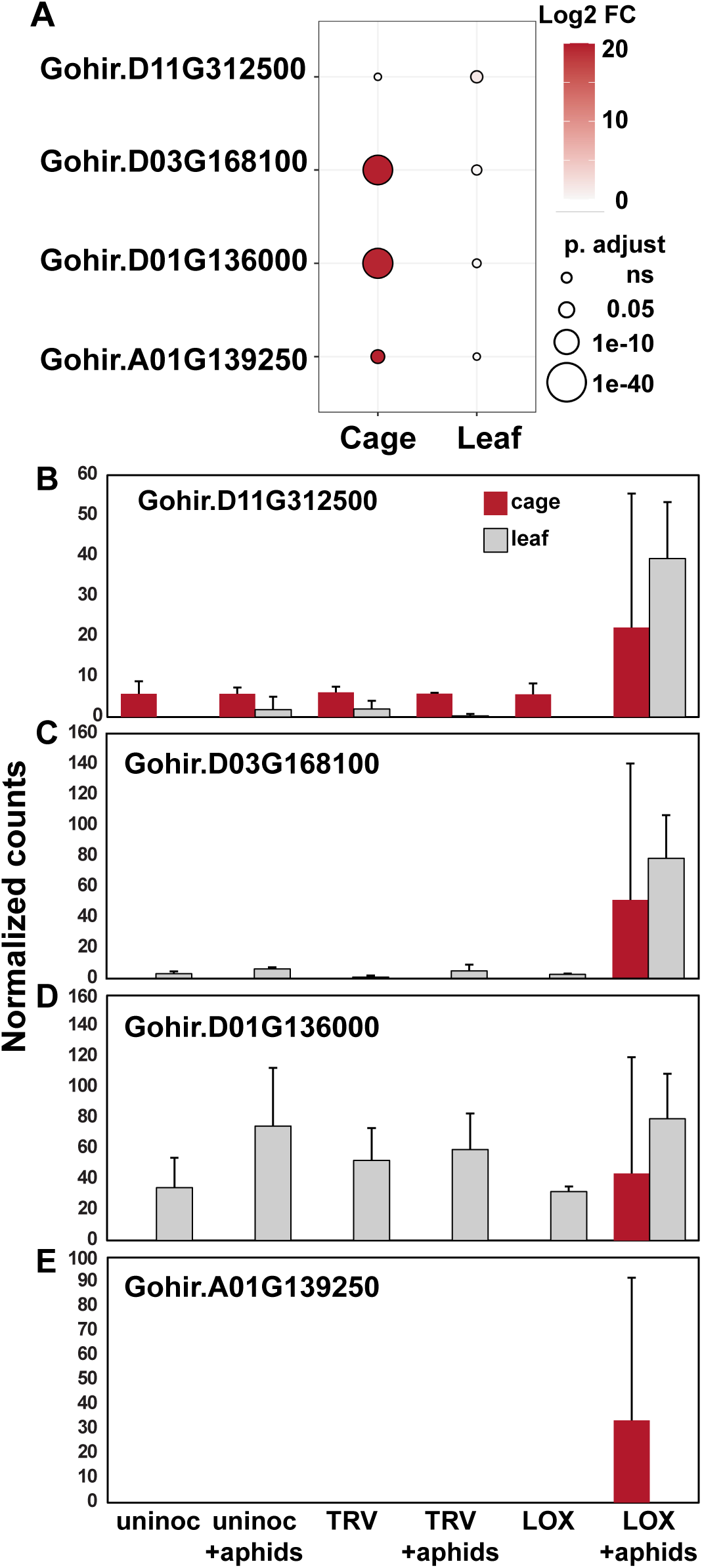
The *GhLOX1,5*-unique DEGs were differentially expressed in caged vs systemic leaves. **A)** Four cotton genes that were uniquely affected by the TRV:GhLOX1,5 + aphid treatments were significantly differentially expressed in caged and systemic leaves. The size of the dots indicate the adjusted *p*-values and the color of the dots indicate the log_2_ fold change between the two leaves. **B-E)** The expression of each gene from **(A)** is shown across all experimental treatments. Transcript levels are represented by normalized counts.

Taken together, these transcriptomic analyses demonstrate that the expression of *GhLOX1* and *GhLOX5* were, in general, not significantly altered by the VIGS treatment, but *GhLOX1* was significantly reduced in the systemic leaves following the cotton aphid stress, consistent with previous findings (McGarry et al., 2024). Perturbing the expression of the 9-LOX-encoding genes impacted the early local genetic networks, influencing cell wall enforcement and phloem transport, and primed systemic defense responses.

### GhLOX1 and GhLOX5 alter the genetic regulation in roots in response to FOV4

Silencing *GhLOX1* and *GhLOX5* significantly delayed the onset, progression, and severity of *Fusarium* wilt disease across multiple independent experiments (McGarry et al., 2024). We sought to determine how the genetic networks in the roots and systemic leaves changed in response to FOV. Cotton seedlings were treated with TRV:GhLOX1,5 or TRV; uninoculated plants were included as controls. At 21 dpi, plants were challenged with FOV or a control (**Fig. S1, S2**). After 72 h of the challenge, the roots and unexpanded systemic leaf were harvested from the replicate plants of all treatments. Neither leaf wilt nor discoloration of the stem vasculature, hallmarks of FOV infections, was observed at this early time point. RNA was isolated from the roots and systemic leaves and used to prepare Illumina RNA-Seq libraries.

We examined whether the virus treatments affected *GhLOX1*, *GhLOX5-2*, and *GhLOX5-9* expression. As shown in **Fig. 5**, the *GhLOX1* homoeologs were strongly expressed in roots, as previously reported (McGarry et al., 2024). *GhLOX1_A*, *GhLOX1_D*, and *GhLOX5-2_A* levels in roots were significantly reduced in the TRV- and TRV:GhLOX1,5-treated plants compared to the uninoculated control plants; *GhLOX5-2_D* expression in roots was significantly reduced in the TRV:GhLOX1,5-treated plants compared to the uninoculated controls (**Fig. 5**). Challenging the TRV:GhLOX1,5-treated plants with FOV significantly reduced *GhLOX1* levels in roots and *GhLOX1_A* expression in leaves relative to the TRV-treated plants challenged with FOV.

**Figure 5:**
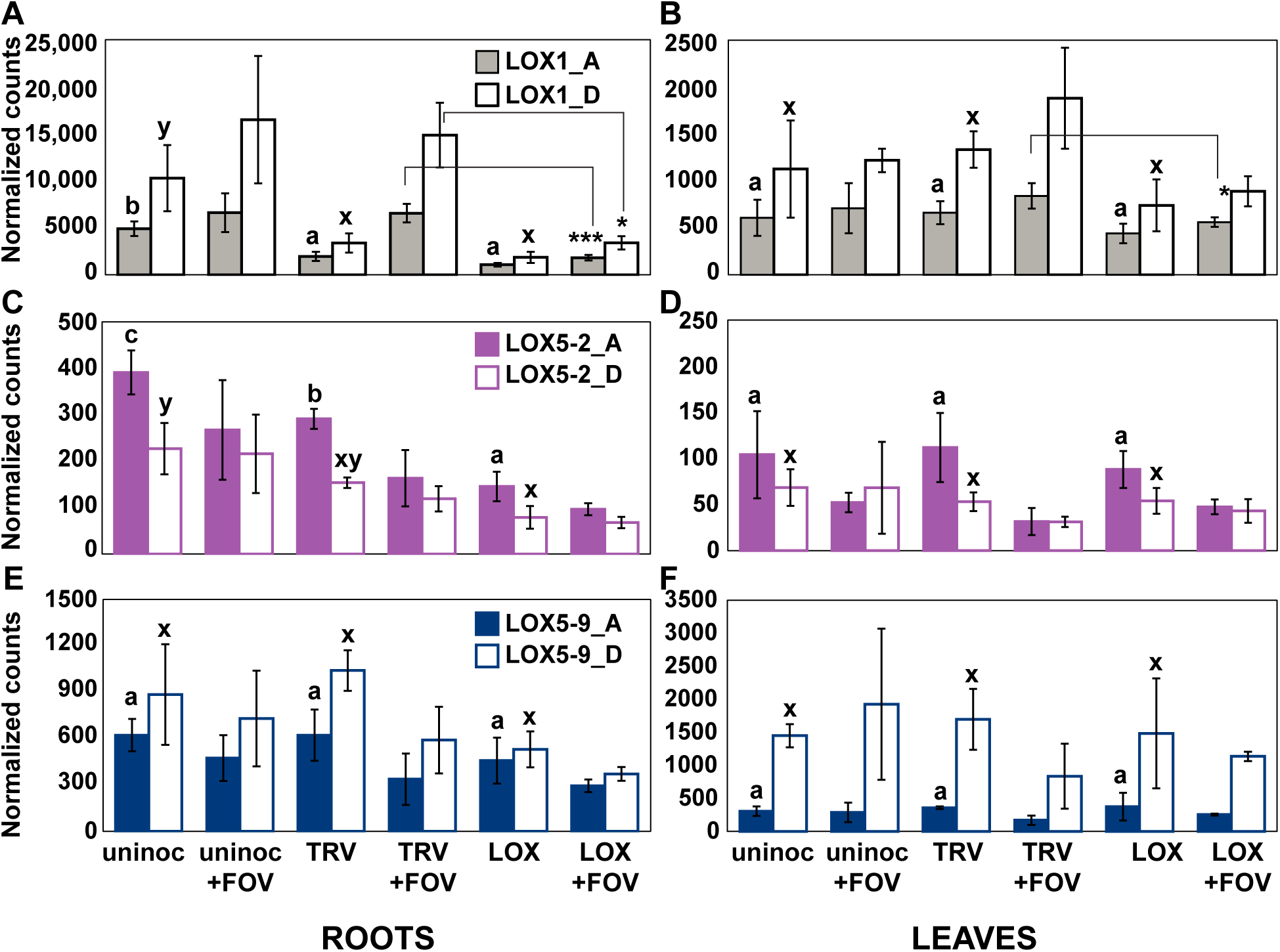
*GhLOX1* and *GhLOX5* were differentially expressed in roots and systemic leaves following virus-induced gene silencing and FOV4 challenges. Uninoculated, TRV, and TRV:GhLOX1,5-treated cotton were challenged with FOV4 or a control (*n* = 3 plants per virus and challenge). The expression of the *GhLOX1* (A, B), *GhLOX5-2* (C, D), and *GhLOX5-9* (E, F) homoeologs (indicated as “_A” or “_D”) in cotton roots **(A, C, E)** and systemic leaves **(B, D, F)** are shown. Relative expression was quantified as normalized counts from RNA-Seq. Error bars are means ± SD. The effects of the viruses were determined among the no-FOV treatments using ANOVA with post-hoc test by Tukey’s HSD, with significant differences (*p* < 0.05) represented by lower-case letters. The effect of FOV on target gene expression was determined by *t*-tests, with * and *** indicating significant differences at *p* < 0.05 and *p* < 0.01, respectively.

We hypothesized that the TRV:GhLOX1,5 treatment altered local signaling networks in cotton roots to delay the onset and progression of *Fusarium* wilt disease in cotton shoots. To test this, we analyzed the transcriptomes from roots and systemic leaves of uninoculated, TRV-, and TRV:GhLOX1,5-treated cotton challenged with FOV or a control treatment. As shown in **Fig. 6A** and **B**, the FOV stress significantly impacted gene expression in all treatments. TRV-treated plants showed the largest number of DEGs up-regulated in response to FOV, which is consistent with target gene expression analyses (**Fig. 5, Table S4** and (McGarry et al., 2024)). The TRV:GhLOX1,5-treated plants challenged with FOV had 97 and 293 DEGs up– and down-regulated, respectively. To better characterize the *GhLOX1,5*-unique DEGs, we performed GO analysis (**Fig. 6C**). The *GhLOX1,5*-associated, up-regulated DEGs were significantly enriched in GO terms related to oxidoreductase activity and abscisic acid (ABA)-receptor signaling. As the classic stress hormone, ABA negatively regulates disease resistance by antagonizing salicylic acid biosynthesis and signaling as well as jasmonic acid and ethylene signaling (Parris et al., 2025). The three DEGs represented by these GO terms encoded predicted pathogenesis-related PR-10 proteins, which share structural similarities with ABA receptors but act as anti-microbials in pathogen and stress responses (Liu & Ekramoddoullah, 2006). The *GhLOX1,5*-associated, down-regulated DEGs were enriched in GO terms related to hydrolases, photosynthesis, and transmembrane transport. Hydrolases, such as esterases and phosphatases, regulate hormone activities by converting the inactive, conjugated forms of hormones into biologically active forms, and FOV is shown to use the host pectin methylesterases to alter cell wall properties to promote fungal invasion (Pecatelli et al., 2026). These findings suggest that *GhLOX1* and *GhLOX5* act through the activation and regulation of hormone signaling, such as with ABA, to promote susceptibility to FOV.

**Figure 6:**
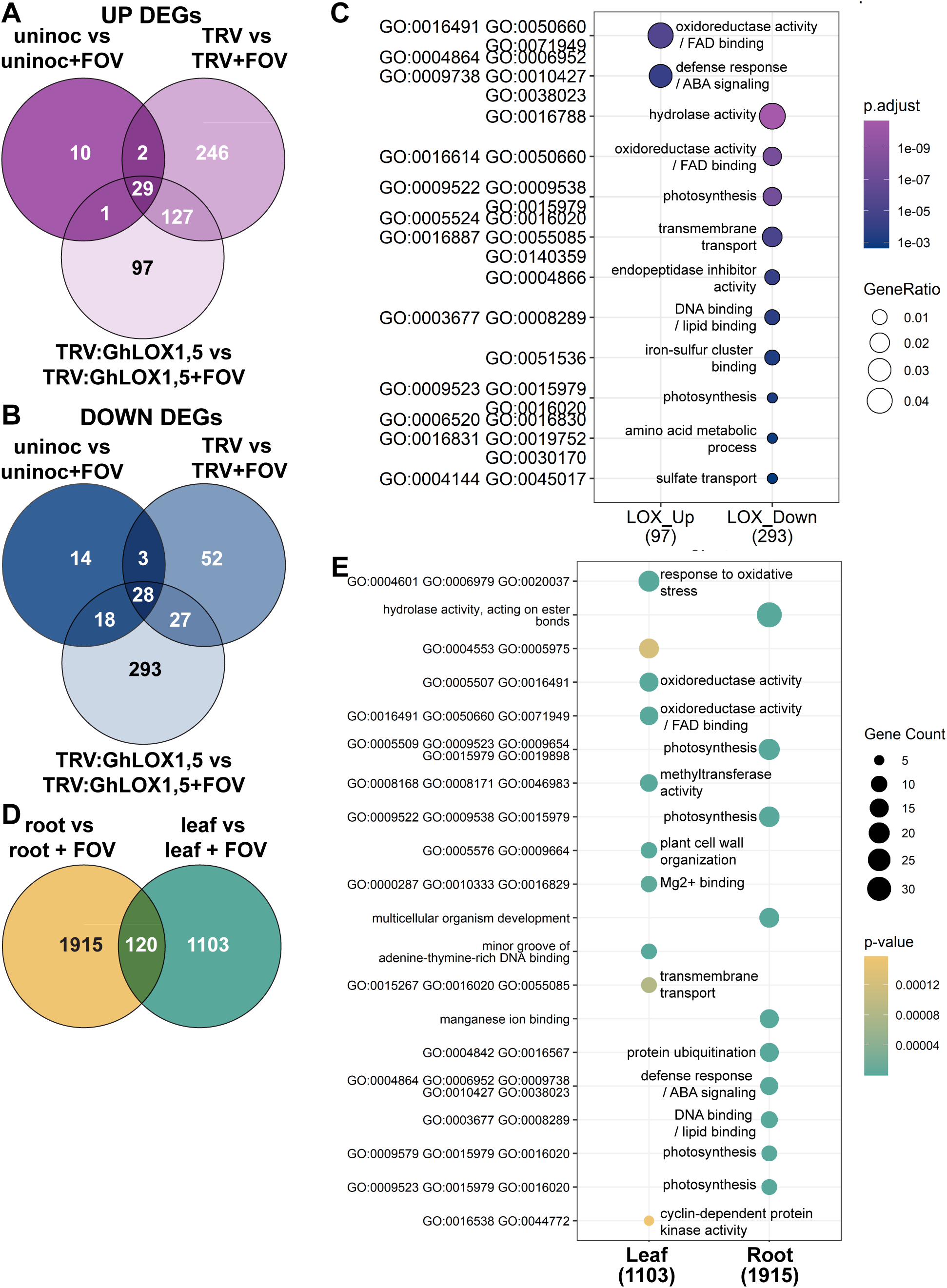
The pathogen FOV4 affected local and systemic genetic networks. **A)** Venn diagrams illustrate significantly differentially expressed genes (DEGs) up– and **B)** down-regulated in pair-wise comparisons between uninoculated, TRV-, and TRV:GhLOX1,5-treated plants challenged with FOV or a control treatment. DEGs had adjusted *p*-values ≤ 0.05 and |log2| fold change ≥ 1. **C)** GO term enrichment among DEGs uniquely up– (97 genes) and down– (293 genes) regulated in response to TRV:GhLOX1,5. Gene ontology (GO) terms are indicated with descriptor provided. Dot size indicates the gene ratio, meaning the number of DEGs associated with the specific pathway, and dot color indicates the adjusted *p*-value. **D)** Venn diagram illustrates the DEGs in leaves and roots in response to FOV across all treatments (*p* ≤ 0.05 and |log2| fold change ≥ 1). **E)** GO terms enriched in the genes differentially expressed in leaves (1103 genes) vs roots (1915) in response to FOV treatment. The dot size indicates the numbers of genes enriched in the corresponding GO terms, with dot color indicating the adjusted *p*-value.

We explored how the roots and systemic leaves responded to FOV at this early time point (**Fig. 6D**). The roots, which were in immediate contact with FOV spores, exhibited a larger number of DEGs than the systemic leaves following 72 h of FOV treatment. GO enrichment analysis indicated that root DEGs were significantly enriched in terms relating to hydrolase activity, photosynthesis, ABA signaling, and DNA binding and lipid binding (**Fig. 6E, Table S5**). The classic stress hormone, ABA is activated in response to root pathogens. *Fusarium oxysporum* f. sp. *conglutinanas* 5176 (Fo5176) triggers the early accumulation of ABA to reprogram root development prior to colonization (Aliaga Fandino et al., 2026). Early Fo5176 treatment resulted in disorganization of the root apical meristem and aberrant patterns of cell division, impairing the differentiation of the protophloem and xylem. These outcomes in turn influenced cell wall composition within the root vasculature to bolster resistance against Fo5176 (Aliaga Fandino et al., 2026). The DEGs from the systemic leaves of plants treated with FOV showed significant enrichment in responses to oxidative stress, methyltransferase activity, and cell wall organization (**Fig. 6E**). These characterizations suggest strong chemical and oxidative defenses, producing secondary metabolites and reactive oxygen species to protect distal tissues.

We then questioned how the TRV:GhLOX1,5-unique DEGs responded in different tissues. GO analysis did not identify any terms as significantly enriched in the leaves of TRV:GhLOX1,5-treated plants (**Fig. 7A**). However, the roots were significantly enriched in terms related to hydrolases, photosynthesis, ABC transporter activity, and oxidoreductase activity (**Fig. 7A**). Hydrolases represented the largest number of DEGs. Notably, members of this enzyme class are linked to biotic stress responses, including the Arabidopsis hydrolase MYZUS PERSICAE-INDUCED LIPASE 1, which is required for basal resistance to green peach aphid and *Fusarium graminearum* (Alam et al., 2022; Archer et al., 2023). Among the TRV:GhLOX1,5-responsive genes, 13 hydrolases showed nearly two- to four-fold lower expression in roots compared to leaves (**Figs. 7B, S3**), and these were associated with the auxin interconversion (PWY-6303) and triacylglycerol/lipid degradation (LIPAS-PWY) pathways. Auxin enhances plant defenses, and different fungal pathogens disrupt biosynthesis or transport to promote pathogenicity (Kidd et al., 2011; Qi et al., 2012; Shi et al., 2022; Zhang et al., 2025; Zheng et al., 2026). The auxin interconversion pathway shifts auxin pools from bioactive to conjugated or stored forms, enabling plant cells to rapidly adjust active auxin levels without *de novo* synthesis or long-distance transport. That the roots of TRV:GhLOX1,5-treated plants showed reductions in these hydrolases suggests a role for bioactive auxin in mitigating FOV infections. The GDSL lipases are a versatile sub-set of enzymes from the lipid degradation pathway that rapidly alter lipid homeostasis in response to pathogens and trigger defense signaling pathways (Ding et al., 2024). Collectively, these findings suggest that the roots of TRV:GhLOX1,5-treated plants activated signaling and remobilized lipids in response to FOV.

**Fig. 7:**
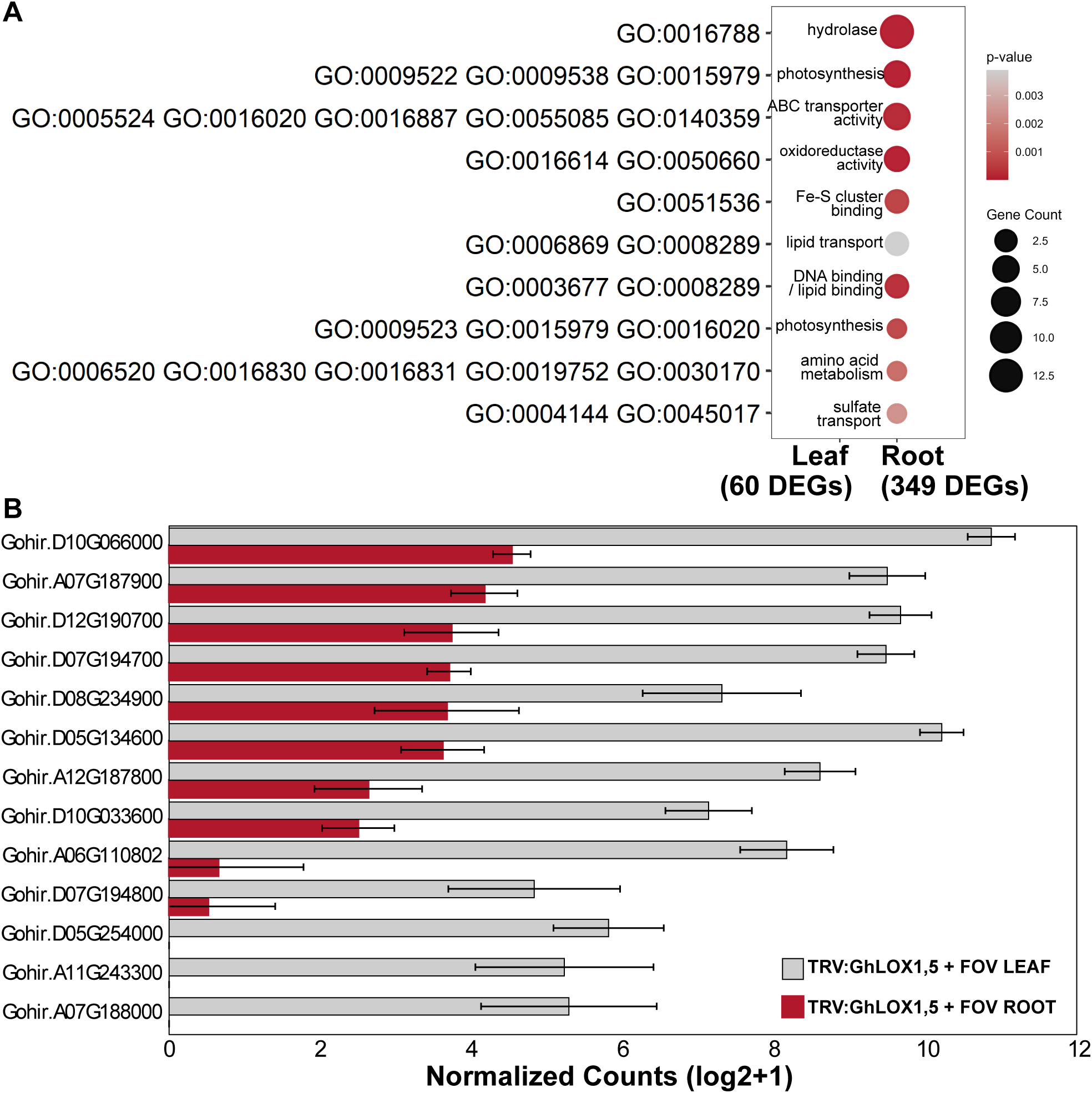
The pathogen FOV4 acted through *GhLOX1* and *GhLOX5* to influence local and systemic genetic networks. **A**) GO term enrichment of DEGs unique to the TRV:GhLOX1,5-treated plants challenged with FOV. No significant enrichment of GO terms was observed among the 60 leaf-specific DEGs. The 349 root-specific DEGs showed significant enrichment of the GO terms shown, with summary annotations indicated. The size of the dots indicates the number of genes represented in each category, with the color of dots reflecting the adjusted *p*-values. **B)** Hydrolases related to auxin interconversion and triacylglycerol/lipid degradation pathways were significantly reduced in the roots compared to the leaves of TRV:GhLOX1,5-treated plants challenged with FOV.

## DISCUSSION

Phloem-feeding pests and fungal pathogens activate diverse defense responses in plants. Physical and chemical barriers, such as the cuticle, cell wall, and antimicrobial compounds, form the first line of defense. If these are breached, plant cells induce multiple protective measures by initiating pattern– or effector-triggered immunity to achieve resistance (Freeman & Beattie, 2008; Rojas et al., 2014; Senthil-Kumar & Mysore, 2013). Jasmonic acid and OPDA, produced via the 13-lipoxygenase pathway, salicylic acid, and ethylene are canonical defense responses generated on exposure to pests and pathogens, and contribute to the mobile signal conferring resistance in distant tissues (Liu & Park, 2021; Vlot et al., 2021). The 9-lipoxygenase-derived gene products are suggested to convey a mobile signal conferring susceptibility (Gao et al., 2009; Gao et al., 2007; Tsitsigiannis & Keller, 2007; Tsitsigiannis et al., 2005; Wilson et al., 2001). This signaling is not as well understood, but it may involve crosstalk with jasmonic acid, phytohormones, and other oxylipins (Ma et al., 2020; Zhou et al., 2014). Despite their potential importance in plant defense, the functions of the 9-LOX-derived signals during biotic stress responses remain poorly resolved in many crop species.

Modest changes in the expression of the 9-LOX-encoding genes in cotton conferred enhanced resilience against biotic stressors (McGarry et al., 2024). These findings led us to probe whether *GhLOX1* and *GhLOX5* influenced broader gene networks preceding disease. Our results suggest that *GhLOX1* and *GhLOX5* contribute to the spatial coordination of structural and immune responses. While not the main drivers of genetic networks affected by cotton aphids or FOV4, *GhLOX1*, *GhLOX5-2*, and *GhLOX5-9* displayed significant intramodular connectivity, indicating functional associations with these stress-response networks. Attacks by insects and pathogens can disrupt cell walls and affect monolignol biosynthesis to activate systemic immune responses (Gallego-Giraldo et al., 2011; Grover et al., 2024; Ojeda-Rivera et al., 2024). Our transcriptomic results from the VIGS with aphids or FOV challenges suggest that the 9-LOX-encoding genes exert other influences. The TRV:GhLOX1,5-treated cotton plants challenged with aphids were characterized by gene products that indirectly influenced cell wall integrity and innate immunity: the sieve element occlusion protein promotes callose deposition to seal damaged sieve elements; the non-specific lipid transfer proteins modify cell walls and activate systemic acquired resistance signaling; and the late-embryogenesis abundant hydroxyproline-rich glycoproteins reinforce cell walls and are often down-regulated during pattern-triggered immunity. Supporting these cell wall-related modifications with the initiation of plant immunity, the systemic leaves from the TRV:GhLOX1,5-treated plants bearing cotton aphids showed enrichment of a predicted Toll receptor protein. This hallmark of effector-triggered immunity suggests early priming of a systemic response.

Compounding changes to oxylipin biosynthesis with biotic stressors impacted hormone signaling and balance. Our findings further suggest that the *GhLOX1* and *GhLOX5* gene products modulate the availability of biologically active hormones, particularly auxin, in the roots when exposed to the fungal pathogen FOV4. Auxin is a key plant hormone that broadly affects development. Auxin homeostasis and transport advance *Fusarium oxysporum* colonization of Arabidopsis roots (Kidd et al., 2011). Arabidopsis lines harboring the synthetic auxin reporter DR5:GUS demonstrated increased GUS staining when infected with *F. oxysporum* compared to a mock treatment. Similarly, treating wild-type Arabidopsis plants with the polar auxin transport inhibitor 2,3,5-triiodobenzoic acid significantly reduced wilt compared to the control treatment. Reducing bioactive auxin levels to limit cell wall expansion and impede FOV penetration of cotton roots is consistent with the delayed onset and progression of *Fusarium* wilt disease observed when *GhLOX1* and *GhLOX5* were perturbed.

Taken together, our findings suggest that the cotton 9-LOX-encoding genes coordinate mobile responses from the immediate sites of cotton aphid infestations and FOV4 infections to modulate systemic defense signaling. Previous research in Arabidopsis proposed that the *AtLOX5* gene products were communicated from the roots to promote susceptibility to green peach aphids in the shoots (Nalam et al., 2012). Our results expand this systemic communication of susceptibility. Challenging the TRV:GhLOX1,5-treated plants with cotton aphids or FOV revealed targets that reinforce plant cell wall structure and expansion and contribute to mobile signals through lipid remobilization to activate systemic immune responses.

## ACKNOWLEDGEMENTS

This research was supported by USDA-NIFA award 2021-67028-34114 (RCM, JS, and BGA) and Cotton Inc. award No. 22-327 (RCM and BGA).

## DATA AVAILABILITY STATEMENT

Transcriptome data are deposited in the NCBI Gene Expression Omnibus (reference pending). The author responsible for the distribution of data and materials described in this article and in accordance with this journal’s policy is RCM.

## AUTHOR CONTRIBUTIONS

RCM and BGA conceived and designed the study. RCM conducted experiments. BGA established and maintained the aphid colony. KD contributed analytical scripts for data analyses. RCM, KD, SP, and SB contributed to WGCNA. RCM, JS, and BGA analyzed and interpreted the data. RCM wrote the paper with input from all authors.

## SUPPLEMENTAL DATA

**Table S1: WGCNA hub genes.** The elite shortlists from the brown, green, greenyellow, salmon, tan, and yellow modules are included on separate tabs. These lists identify genes (indicated by Gene_ID) as master regulators of each module based on the strict module membership (Hub_Score_MM) threshold scores and network connectivity (kWithin). GO terms with functional descriptions are included.

**Table S2: GO enrichment of DEGs from uninoculated, TRV-, and TRV:GhLOX1,5-treated plants responding to the cotton aphid treatment.** The up– and down-regulated DEGs, shown in the Venn diagrams (**Fig. 3**), GO terms, descriptions, gene ratios, adjusted *p* values, *q*-values, cotton gene ID, and counts of genes characterized are indicated.

**Table S3: GO enrichment of DEGs from caged leaves bearing vs systemic leaves following the aphid challenge.** GO term enrichment of the DEGs unique to the caged and systemic leaves, depicted in the Venn diagram (**Fig. 3**), are indicated, along with gene ratios, adjusted *p*-values, *q* values, gene ID, count, and GO descriptions.

**Table S4: GO enrichment of DEGs from uninoculated, TRV-, and TRV:GhLOX1,5-treated cotton plants responding to the FOV4 treatment.** The up– and down-regulated DEGs, shown in the Venn diagrams (**Fig. 6**), GO terms, descriptions, gene ratios, adjusted *p* values, *q*-values, cotton gene ID, and counts of genes characterized are reported.

**Table S5: GO term enrichment of tissue-specific DEGs responding to FOV4.** The systemic leaf– and root-unique GO terms are indicated, with gene ratio, adjusted *p*-values, *q*-values, gene ID, gene count, and GO descriptions.

**Figure S1: VIGS experiments with biotic stressor challenges.** TRV:GhLOX1,5 was constructed with VIGS silencing sequences targeting *GhLOX1*, *GhLOX5-2*, and *GhLOX5-9* arranged in tandem (McGarry et al., 2024). TRV:GhLOX1,5 and TRV were delivered to cotton plants; uninoculated plants were included as controls. At 21 dpi, VIGs plants and controls were challenged with FOV or a control. After 72 h, the roots and systemic leaves were harvested from three replicate plants of each treatment and prepared for RNA-Seq. In parallel experiments, the VIGS plants and controls at 21 dpi were challenged with cotton aphids or a control. After 72 h, the leaves bearing the cages and systemic leaves were harvested from three replicate plants per treatment and prepared for RNA-Seq. Scale bars are 500 μm.

**Fig. S2: RNA-Seq analysis pipeline.** We adapted previous pipelines (McGarry & Ayre, 2024) for these experimental designs. Viruses were delivered via *Agro*-infiltration to cotton cotyledons at 4 dpg. At 21 dpi, plants were challenged with FOV or cotton aphids. After 72 h, the local and systemic tissues were harvested and prepared for RNA-Seq. Reads were concatenated and analyzed for quality control (FASTQC). Quality reads were aligned to the *G. hirsutum* reference using HISAT2, and transcripts were assembled with StringTie. The raw counts were analyzed in R Studio to perform differential gene expression using DESEQ2. The results from these analyses were visualized by Venn diagrams and dotplots, and gene function was predicted using GO term enrichment analyses and WGCNA.

**Fig. S3: Aphid infestations of TRV-treated plants altered gene expression.** TRV-treated cotton plants challenged with cotton aphids exhibited the greatest numbers of differentially expressed genes (**Fig. 3**). DEGs were characterized by GO enrichment analysis. GO terms and corresponding annotations are shown. The size of the dots represents the gene ratio and the color coding indicates the adjusted *p*-values.

**Fig. S4: FOV acted through *GhLOX1* and *GhLOX5* to activate expression of hydrolase-encoding genes in cotton roots.** The relative expression of target genes, indicated as the log_2_ fold change, is shown in the leaves and roots of replicate plants (*n* = 3) for each treatment.

