## Supplementary material for "Disrupting 9-oxylipin biosynthesis influences local and systemic gene networks to negotiate reduced susceptibility to insects and pathogens of cotton (*Gossypium hirsutum*)": Fig. S1

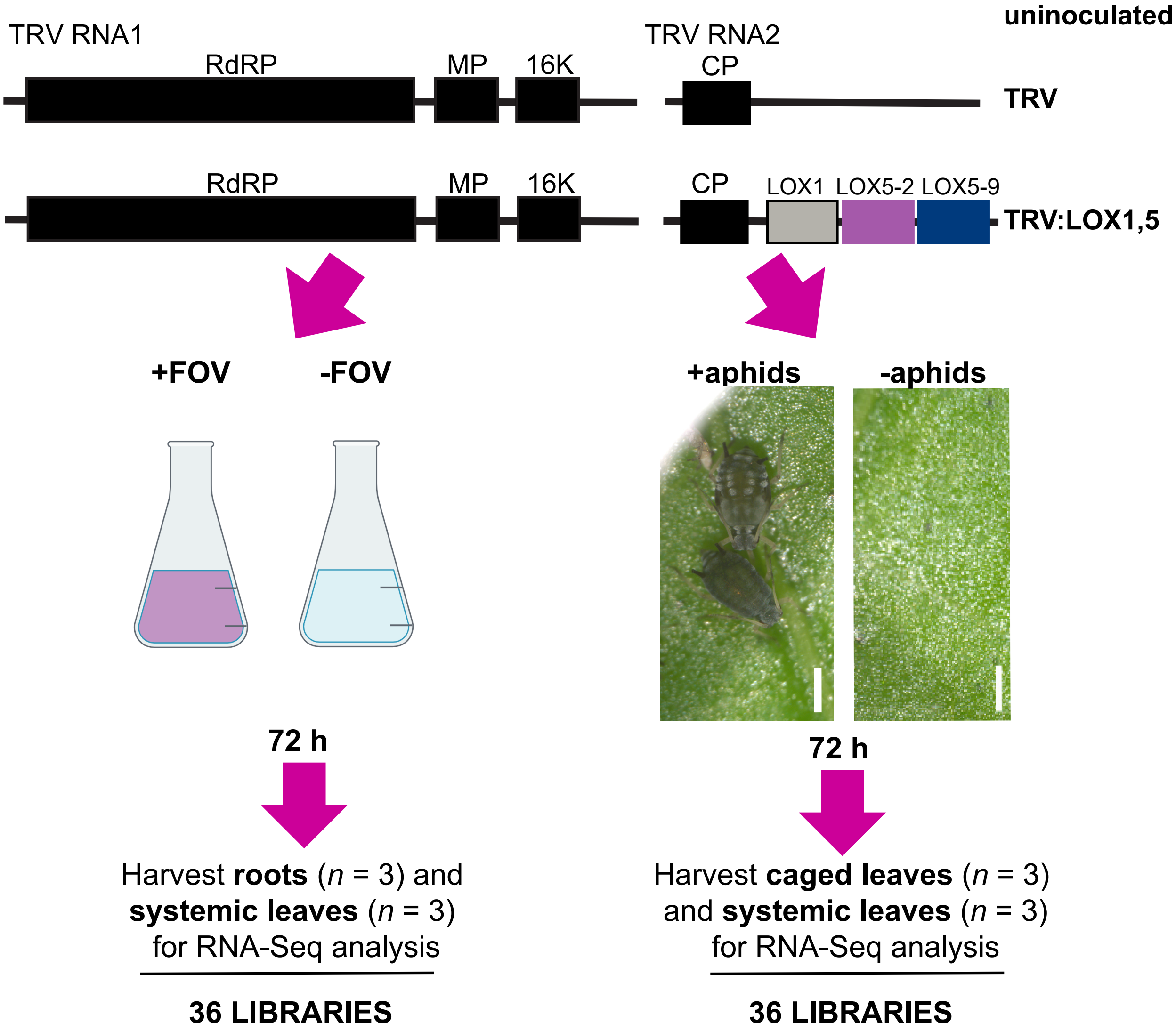



**Figure S1: VIGS experiments with biotic stressor challenges.** TRV:GhLOX1,5 was constructed with VIGS silencing sequences targeting *GhLOX1*, *GhLOX5-2*, and *GhLOX5-9* arranged in tandem (McGarry et al., 2024). TRV:GhLOX1,5 and TRV were delivered to cotton plants; uninoculated plants were included as controls. At 21 dpi, VIGs plants and controls were challenged with FOV or a control. After 72 h, the roots and systemic leaves were harvested from three replicate plants of each treatment and prepared for RNA-Seq. In parallel experiments, the VIGS plants and controls at 21 dpi were challenged with cotton aphids or a control. After 72 h, the leaves bearing the cages and systemic leaves were harvested from three replicate plants per treatment and prepared for RNA-Seq. Scale bars are 500 μm.
