## Supplementary material for "Disrupting 9-oxylipin biosynthesis influences local and systemic gene networks to negotiate reduced susceptibility to insects and pathogens of cotton (*Gossypium hirsutum*)": Fig. S2

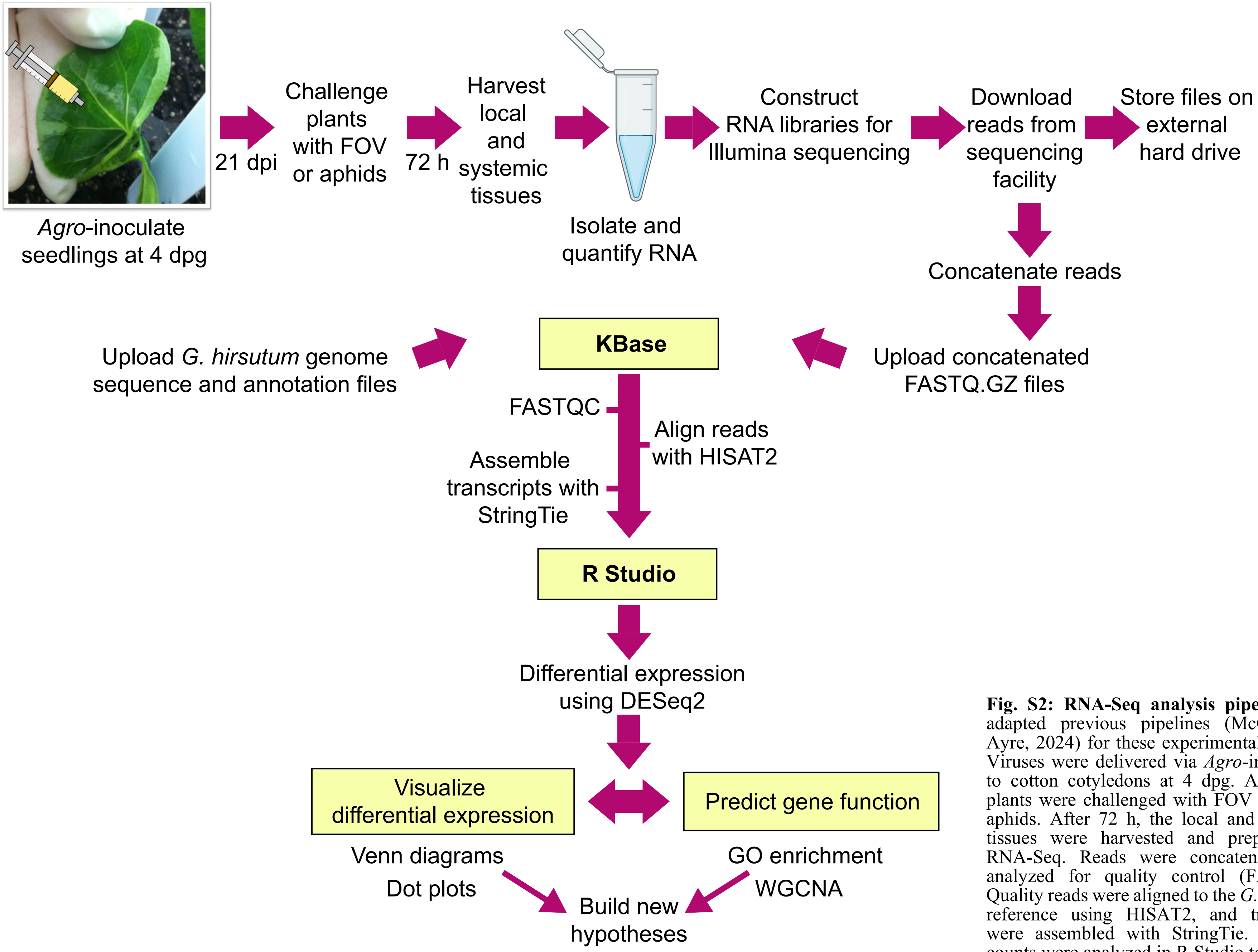



**Fig. S2: RNA-Seq analysis pipeline.** We adapted previous pipelines (McGarry & Ayre, 2024) for these experimental designs. Viruses were delivered via *Agro*-infiltration to cotton cotyledons at 4 dpg. At 21 dpi, plants were challenged with FOV or cotton aphids. After 72 h, the local and systemic tissues were harvested and prepared for RNA-Seq. Reads were concatenated and analyzed for quality control (FASTQC). Quality reads were aligned to the *G. hirsutum* reference using HISAT2, and transcripts were assembled with StringTie. The raw counts were analyzed in R Studio to perform differential gene expression using DESEQ2. The results from these analyses were visualized by Venn diagrams and dotplots, and gene function was predicted using GO term enrichment analyses and WGCNA.
