## Supplementary material for "Disrupting 9-oxylipin biosynthesis influences local and systemic gene networks to negotiate reduced susceptibility to insects and pathogens of cotton (*Gossypium hirsutum*)": Fig. S3

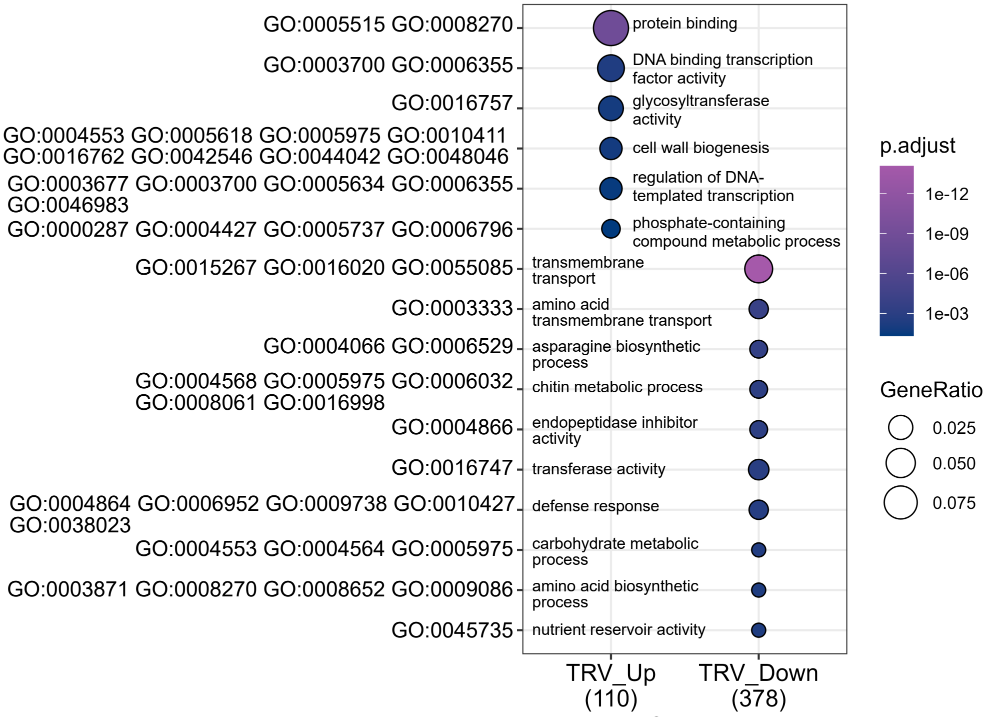



**Fig. S3: Aphid infestations of TRV-treated plants altered gene expression.** TRV-treated cotton plants challenged with cotton aphids exhibited the greatest numbers of differentially expressed genes (**Fig. 3**). DEGs were characterized by GO enrichment analysis. GO terms and corresponding annotations are shown. The size of the dots represents the gene ratio and the color coding indicates the adjusted *p*-values.
