## Supplementary material for "Disrupting 9-oxylipin biosynthesis influences local and systemic gene networks to negotiate reduced susceptibility to insects and pathogens of cotton (*Gossypium hirsutum*)": fig. S4

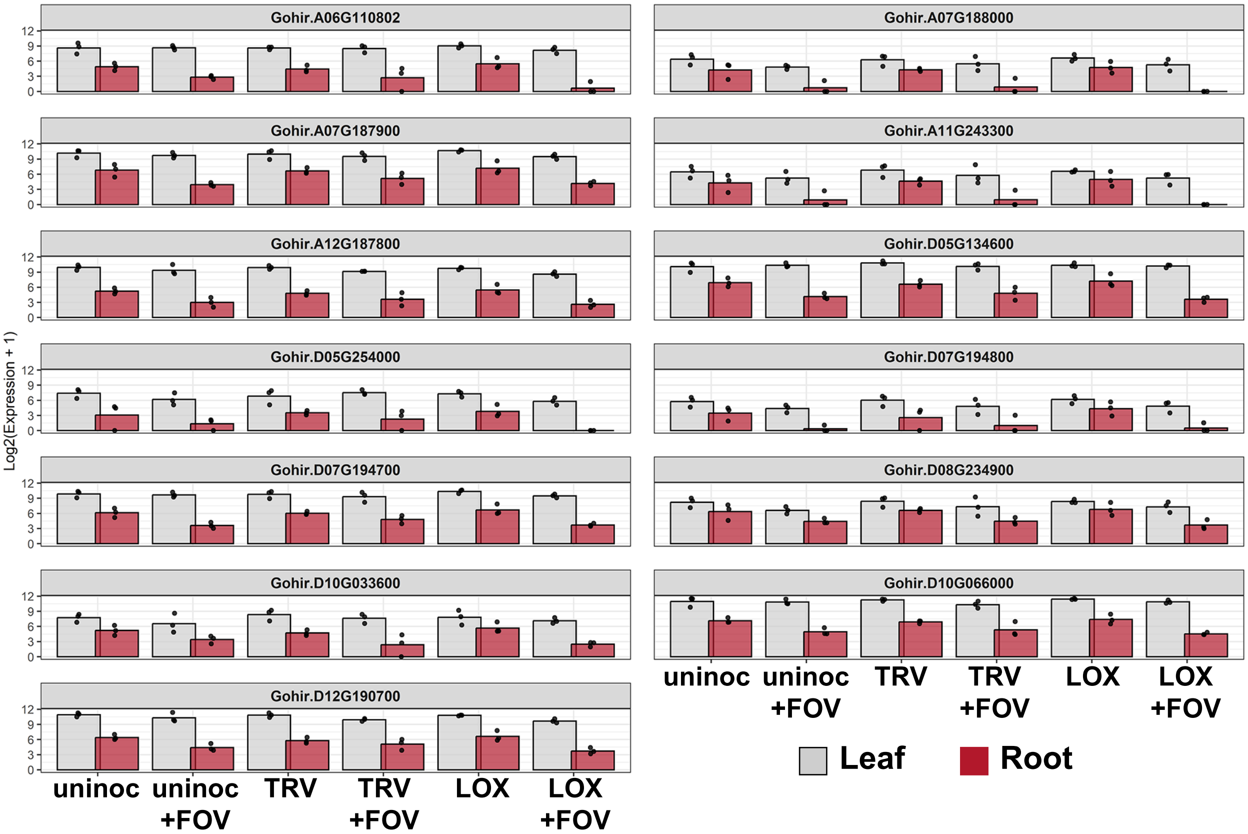


**Fig. S4: FOV acted through *GhLOX1* and *GhLOX5* to activate expression of hydrolase-encoding genes in cotton roots.** The relative expression of target genes, indicated as the $\log_2$ fold change, is shown in the leaves and roots of replicate plants ($n = 3$) for each treatment.
